# Parallel and convergent evolution of receptor-like kinases in green plant lineages

**DOI:** 10.64898/2026.12.21.775767

**Authors:** Yu-Qian Jiang, Peng Zhao, Sai-Xi Li, Wen-Shen Wu, Zhen Zeng, Yan-Mei Zhang, Yang Liu, Jian-Qun Chen, Zhu-Qing Shao

**Author notes:** Corresponding authors (Z.Q.S.), (J.Q.C.) and (Y. L.). These authors contributed equally to this work (Yu-Qian Jiang, Peng Zhao, Sai-Xi Li).

## Abstract

Receptor-like kinases (RLKs) constitute a large family of transmembrane receptors in plants, characterized by diverse extracellular domains (ECDs) that sense self and external signaling molecules. In this study, we characterized the landscape and evolutionary road maps of the RLK family across 916 green plant species. Our analysis reveals high RLK abundance in chlorophytes, reflected in both gene copy number and ECD diversity. Phylogenetic analysis reveals that the majority of RLKs in streptophytes and chlorophytes were independently amplified from two distinct ancestral lineages (designated RLK I and RLK II, respectively). Furthermore, RLK expansion coincided with the colonization of terrestrial environments and increased morphological complexity in streptophytes, as well as the evolution of multicellularity in chlorophytes, while independent RLK reduction in streptophytes occurred during lifestyle or habitat specialization. Comparative analysis of ECD profiles in streptophytes and chlorophytes revealed repeated convergent recruitment of a common suite of ECD types in these two anciently separated lineages. By mapping ECDs onto the phylogeny of RLK I genes, our results support that the leucine-rich repeats (LRRs) are the most ancient ECD type, with subsequent domain-shuffling events driving the diversification of ECD profiles in this lineage. These findings provide novel insights into the diversification and adaptive evolution of RLKs and their ECD repertoires in green plants.

## INTRODUCTION

Signal perception is a fundamental biological process that enables organisms to survive and adapt to complex and dynamic environments (Boller and Felix, 2009; Wegner et al., 2023). Throughout their evolutionary transition from aquatic to terrestrial habitats, green plants have recruited a multitude of membrane-localized proteins that function as signal receptors (Liu et al., 2023; Ngou et al., 2022; Ngou et al., 2026; Ngou et al., 2024; Zhang et al., 2023). Among these, the receptor-like kinase (RLK) family stands out as one of the most extensively studied and functionally significant groups of plant receptors (Morris and Walker, 2003). Over the past three decades, hundreds of functional RLKs have been identified and characterized in plants, where they play critical roles in perceiving both self-derived or external signals. These RLKs regulate a wide range of biological processes, including plant development, reproduction, and responses to biotic and abiotic stresses (Albert et al., 2020; Bender and Zipfel, 2023; Limpens et al., 2015; Marshall et al., 2012; Morillo and Tax, 2006; Zipfel and Oldroyd, 2017).

The first plant RLK gene was cloned in maize (Walker and Zhang, 1990). Subsequent identification of homologous proteins with similar domain architectures across diverse plant species led to the establishment of the term “receptor-like kinase” for this protein family (Walker, 1993). A canonical plant RLK is characterized by three distinct domains: (1) an N-terminal extracellular domain (ECD) that can bind to a variety of ligands, (2) a central transmembrane domain (TMD) that anchors the protein to the plasma membrane (PM), and (3) a C-terminal intracellular kinase domain (KD) responsible for transmitting phosphorylation signals to the intracellular partners (Shiu and Bleecker, 2001b). Phylogenetic analyses based on the KD have revealed that RLKs from streptophytes, along with *Drosophila* Pelle and human Interleukin-1 Receptor-Associated Kinases (IRAKs), form a monophyletic group known as the RLK/Pelle family (Shiu and Bleecker, 2003; Shiu et al., 2004).

Building on pioneering works from two decades ago that established the methodology for RLK identification and classification (Shiu and Bleecker, 2001b; 2003), the abundance and functional diversity of RLKs have been extensively investigated in land plants (Dievart et al., 2020; Gish and Clark, 2011; Gong and Han, 2021; Lehti-Shiu et al., 2009; Ngou *et al*., 2022; Ngou *et al*., 2024). Notably, canonical RLK architectures were recently identified from chlorophytes (Dievart *et al*., 2020; Ngou *et al*., 2026; Ngou *et al*., 2024), suggesting the RLK family likely originated in the last common ancestor of green plants. Throughout plant evolution, major environmental changes may impose the need to green plants in perceiving increasingly complex external signals. In parallel, multicellularity and organismal complexity arose independently in chlorophytes and streptophytes, which likely required an improved perception of self-derived signals. Given the critical role of RLKs in signal perception (Morris and Walker, 2003; Ngou *et al*., 2026), it is of significant interest to investigate how RLK profiles evolved in response to these transitions. Previous studies have revealed substantial expansions in specific RLK subfamilies across multiple green plant lineages (Lehti-Shiu *et al*., 2009; Ngou *et al*., 2024). However, a more comprehensive understanding of RLK evolution and ECD diversification under an integrated phylogenetic framework across a much broader spectrum of green plants, especially in chlorophytes, has remained underexplored. Addressing these questions will provide valuable insights into the mechanisms underlying plant adaptation to both intrinsic and environmental changes.

In this study, by analyzing a broader taxonomic spectrum of chlorophytes, we uncovered a large number of RLK genes with diverse ECDs across them. Phylogenetic analyses revealed that chlorophytes and streptophytes independently amplified RLKs from two distinct kinase lineages present in their common ancestor, while also convergently recruited a shared set of ECDs during RLK diversification from both structure and domain annotation perspectives. RLK expansion in chlorophytes and streptophytes associated with multicellular evolution and increased morphological complexity beyond immunity, respectively. Furthermore, both RLK family size and ECD complexity display reduction in specialized lifestyles or habitats (SLH) plants. In addition, evolutionary and phylogenetic analyses of the dominate RLK class of streptophytes indicate that the ancestral RLKs may have the LRR domain as ECD, while frequent domain-swapping amplified ECD diversity throughout streptophyte evolution, with some functionally characterized ECDs found in RLKs being independently integrated multiple times. These findings expand our knowledge in the dynamic and complex evolutionary history of RLKs and the ECD diversity throughout green plant lineages, shaping by both lineage-specific innovations and convergent adaptations.

## RESULTS

### RLK genes are abundant and expanded in multicellular chlorophytes

To facilitate high through-put retrieve RLKs from green plant proteomes, we developed an integrated pipeline named RLK Automatic Detector (RAD) (Supplemental Figure 1A, see Methods). Using *Arabidopsis thaliana* proteome as an example, RAD identified 479 RLKs, which was largely consistent with previous reports and nearly identical to a recent deepTMHMM-based dataset (Yin et al., 2024), with only a small number of additional proteins (Supplemental Figure 1B, Supplemental Table 1). Subcellular localization assays confirmed that most of these additional proteins were membrane-localized, and several have been reported previously (Supplemental Figure 1C and D). RAD also recovered three IRE1 copies, which are endoplasmic reticulum membrane proteins with a TMD-KD architecture (Cai et al., 2017; Carrillo et al., 2024; Hua et al., 2012). These results support RAD as a reliable tool for high-throughput identification of RLKs in plant proteomes.

The absence of canonical RLK structures outside the streptophyte lineage was initially questioned by (Dievart *et al*., 2020), who reported a putative LRR-RLK in *Chlorella variabilis*, and recently substantiated by (Ngou *et al*., 2024), who identified 10 LRR-RLKs across three of the 13 surveyed chlorophyte species. To elucidate the variation of RLK profile and ECD diversity across chlorophyte species, we extended chlorophyte sampling, including 51 genomes from 11 chlorophyte classes (Supplemental Table 2) and identified RLKs via RAD across them. The result revealed the number of RLK genes vary widely and can be abundant among chlorophytes (Figure 1A). Among canonical RLKs, LRR-RLKs are the most abundant type, especially in Chlorodendrophyceae and Trebouxiophyceae (Figure 1A), consistent with the report of LRR-RLK in chlorophytes by the previous study (Ngou *et al*., 2024). In contrast, LRR-RLKs are rare or absent in most other chlorophyte lineages. We also identified diverse ECD types across chlorophyte genomes beyond the LRRs (Figure 1A). Many types show distinct taxon-specific distributions and are less frequent in land plant RLKs. For example, Cache and Jacalin are distributed only in Chlorophyceae. This broader pattern expands the known repertoire of ECDs in chlorophytes.

**Figure 1.**
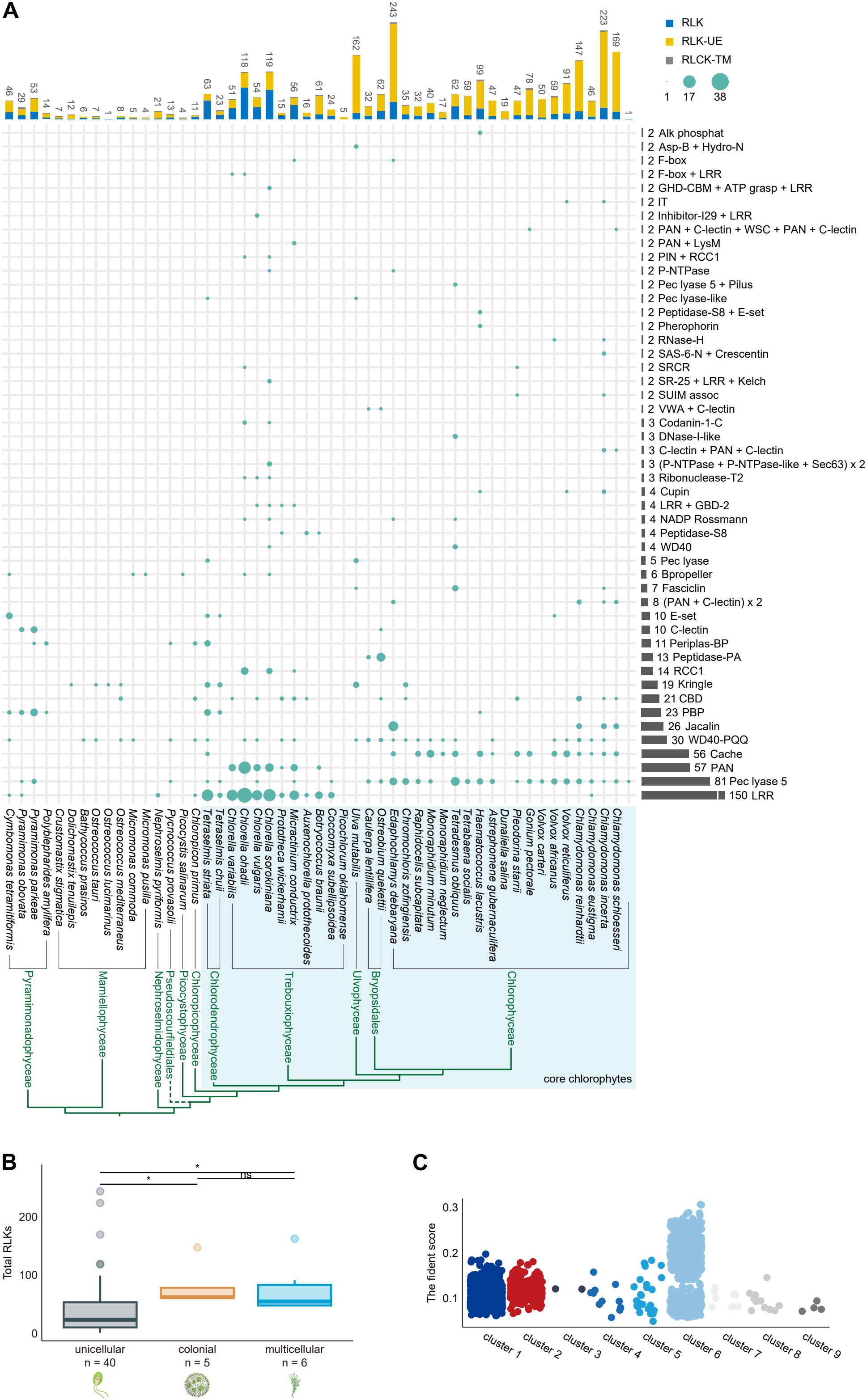
Distribution and characteristic of RLKs across chlorophyte species. **(A)** Distribution of identified RLKs in chlorophytes. Dot size and color indicate RLK numbers. The top bar plot shows RLK numbers per species. The right bar plot shows total RLK numbers per ECD. Only RLKs with ECDs appearing at least twice are included. The bottom cladogram shows phylogenetic relationships among chlorophyte classes. Dashed lines indicate uncertain relationships. The tree is adapted from Yang et al. 2023. **(B)** Box plot of RLK numbers across chlorophyte multicellularity groups. Statistical significance (ns, not significant; * *P*-value < 0.05) was assessed using the Wilcoxon rank sum test with false discovery rate (FDR) correction. **(C)** Dot plot of FoldSeek identity scores for aligned structure pairs among nine major clusters. See Supplemental Table S4 for details.

Given that chlorophytes have independently evolved multicellularity multiple times (Kirk, 2005; Ma et al., 2023), we examined whether the variation of RLK copy number is associated with this major transition. By classifying chlorophytes into unicellular, colonial, and multicellular groups (Umen and Herron, 2021; Umen, 2014) (Supplemental Table 3), we found that both colonial and multicellular lineages harbor significantly more RLKs than unicellular species (Figure 1B, Supplemental Table 4), suggesting RLK expansion could associate with multicellularity in chlorophytes.

In addition to diverse canonical RLKs, 69.64% of chlorophyte RLKs possess extracellular regions of seven or more amino acid residues (Supplemental Figure 3A– B). This length represents the minimum required for domain identification using HMMscan against Pfam-A database. We therefore classified these RLKs containing greater than or equal to 7 extracellular residues as RLK with Unannotated Extracellular regions (RLK-UEs). A recent study suggested that novel functional domains may reside within uncharacterized N-terminal extracellular regions of RLKs (Liu et al., 2024). To explore the structural potential of those chlorophyte RLK-UEs, we predicted the structure of their extracellular regions via Colabfold (Kim et al., 2025) and identified 718 high-confidence extracellular structures (see Methods). These structures were then grouped into nine clusters based on pairwise TM-scores (Supplemental Figure 3A–C, Supplemental Table 5). After comparing them against the *A. thaliana* and *Z. mays* RLK structures acquired from the AlphaFold Protein Structure Database (AFDB), we found most pairwise Fident scores between chlorophyte RLK-UE extracellular regions and angiosperm RLK ECDs were below 0.3 (Figure 1C), indicating less than 30% sequence identity even in structural aligned regions. Furthermore, eight of the nine clusters each predominantly matched a single angiosperm RLK ECD type (Supplementary Figure 3D, Supplemental Data Set 1), indicating that similar ECDs arose independently in chlorophyte and streptophyte RLKs or diverged severely in sequence over long-time evolution.

### Two distinct RLK lineages independently expanded in chlorophytes and streptophytes

Given the substantial number of RLKs in chlorophytes and their similar structure of extracellular regions comparing to angiosperm RLK ECDs, we sought to determine whether RLKs in chlorophytes and streptophytes share a common KD origin in the ancestor of green plants, or instead arose independently from distinct lineages. Based on the phylogenetic tree of the KD sequences of representative RLKs in 75 representative green plant species, 36 animal kinases from the previous study and an outgroup kinase APH3 from previous studies (Chen et al., 2017; Shiu and Bleecker, 2003), we found that RLKs from chlorophytes and streptophytes form three deeply separated major lineages, designated as RLK I, RLK II and RLK III, respectively (Figure 2A, Supplemental Data Set 2). The RLK I lineage includes the majority of streptophyte RLKs and a few chlorophyte RLKs, clustering with the *Drosophila* Pelle and human IRAKs. This clade corresponds to the previously defined RLK/Pelle family (Shiu and Bleecker, 2001a; 2003). The RLK II lineage is dominated by RLKs from chlorophytes, which cluster with a small number of RLKs from charophytes and animal receptor tyrosine kinases (RTKs), Raf kinases and TGFβs. The RLK III lineage comprises a few green plant RLKs with other animal kinases, including the conserved and low-copy-number IRE1 genes found in both plants and animals.

**Figure 2.**
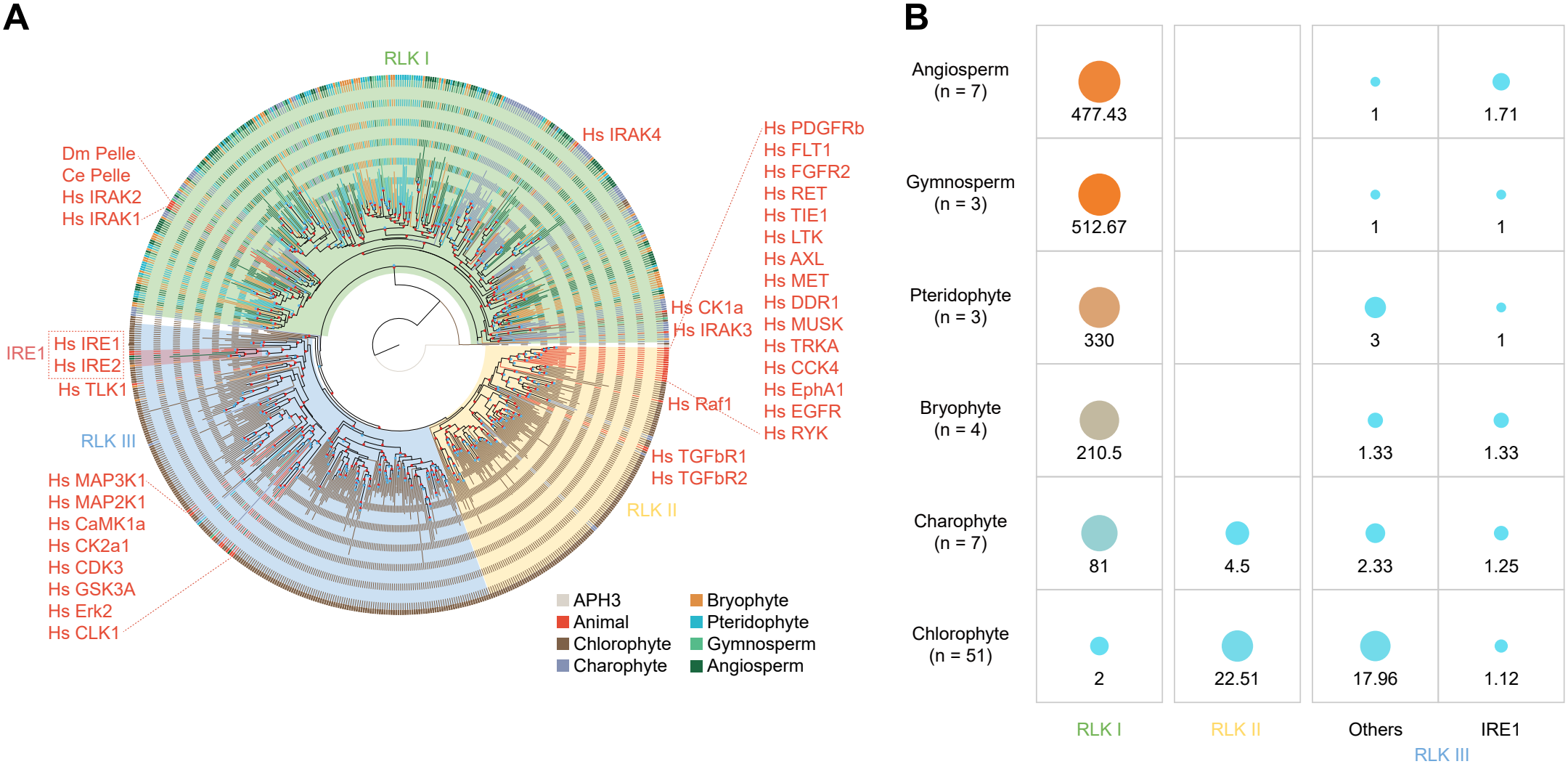
Independent expansion of RLK lineages across green plants. **(A)** Phylogenetic tree of kinase domain sequences from 75 representative green plants and 36 animal kinase domain sequences. Animal kinases are labeled in red. The APH3 kinase is used as the outgroup. Nodes with SH-aLRT ≥ 80 and UFboot ≥ 90 are marked with red and blue circles, respectively. **(B)** Average number of RLKs per taxon in 75 representative green plants. Values are indicated below each circle, with dot color and size representing the average count (dot size = log10(average number + 1)). The IRE1 clade, a subclade within RLK III, is displayed separately.

Phylogenetic mapping of RLKs from the 75 species revealed distinct patterns of inheritance and expansion in the composition of the three RLK lineages across green plants (Figure 2B). Chlorophytes RLKs are primarily composed of members from the RLK II lineage, with very few RLK I genes. In contrast, streptophytes RLKs are dominated by RLK I genes, while RLK II genes are found only in charophytes at low copy numbers. These findings indicate that green plant RLKs are largely derived from two ancient divergent kinase lineages, and land plant RLKs are mostly composed by the RLK I lineage. Considering the kinase HMM model may be less effective in searching chlorophyte kinases, we also searched distant kinases through iteratively searching and identified additional 164 RLK candidates (78 from chlorophytes and 86 from streptophytes, Supplemental Figure 4). Sequence alignments of these RLK candidates (Supplemental Table 6) assigned 120 RLK candidates to the three RLK lineages. Among them, all chlorophyte-derived RLK candidates mapped to RLK II (12 genes) and RLK III (28 genes), whereas streptophyte sequences mapped predominantly to RLK I, with only a single charophyte gene falling into RLK III. These results further supported the parallel expansion of RLK I genes in streptophytes and RLK II genes in chlorophytes.

To determine the timing of TMD acquisition across different RLK lineages, we constructed a comprehensive eukaryotic protein kinase (ePK) phylogeny by incorporating deeply branching taxa, including the 75 representative green plants, 16 rhodophytes, five animal species, a prasinodermophyte, and a glaucophyte (Supplemental Figure 5, Supplemental Table 2, and Supplemental Data Set 3). We identified their ePKs using RAD and classified them according to (Lehti-Shiu and Shiu, 2012). The resulting tree confirmed that RLK I and RLK II were deeply separated lineages (Supplemental Figure 5). Notably, TMD-containing RLK I members were detected in prasinodermophyte, rhodophytes, and the glaucophyte. This distribution suggests that the TMD fusion event in the RLK I lineage likely occurred at least before the divergence of Archaeplastida. Both RLK II and RLK III genes are interspersed among numerous ePKs lacking TMDs. This scattered distribution complicates the precise determination of when TMD fusion events occurred in RLK II and RLK III lineages. In summary, both phylogenetic analyses support a consistent conclusion. The RLK I and RLK II lineages underwent independent expansions and constitute the dominant RLK repertoires in streptophytes and chlorophytes, respectively.

### Convergent and lineage-specific ECD integration of RLKs in chlorophytes and streptophytes

Despite the majority of RLKs in streptophytes and chlorophytes belong to two distinct lineages (RLK I and RLK II), structural convergence was observed between the extracellular regions of chlorophyte RLK-UEs and streptophyte RLK ECDs. To further explore the potential of independent recruitment of similar ECDs by the two lineages, we compared all annotated ECDs across these two RLK lineages. Because phylogenetic analysis of RLK genes across 916 species was not feasible, we assigned RLKs from these species to the RLK I and RLK II lineages based on sequence mapping (Supplemental Figure 6). This classification allowed us to extract ECDs specific to each lineage (Supplemental Table 7). The RLK I possess more lineage-specific ECDs than RLK II, a difference largely attributed to the unequal number of species in each group. Despite this disparity, the two lineages share a core set of 72 (19.14%) domains when the cutoff of domain occurrence was set to at least five species (Figure 3A, Supplemental Table 8), suggesting convergent recruitment of these domains. In contrast to domain composition in ECDs, domain combinations show an asymmetry (Figure 3B, Supplemental Table 8). Among domain combinations present in at least five species, no lineage-specific domain combinations were detected for RLK II. However, RLK I retained 389 lineage-specific domain combinations, while sharing only six with RLK II. This indicated that RLK I expanded its ECD diversity not only through domain recruitment but also extensively through lineage-specific combination of those domains.

**Figure 3.**
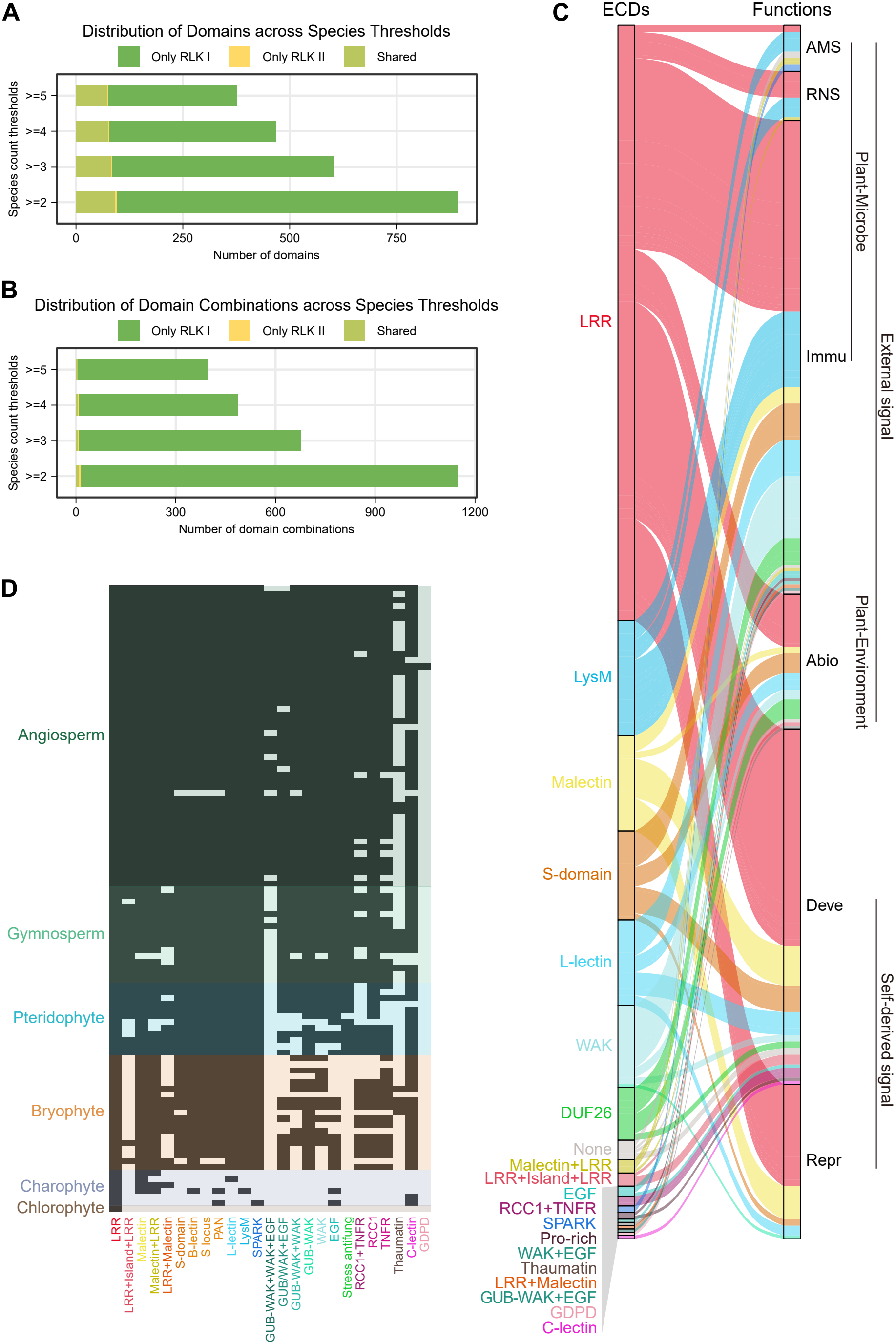
ECD profiles across RLK lineages, functional categories, and green plant lineages. **(A–B)** Bar plots showing the overlap of domain types (A) and domain combinations (B) between RLK I and RLK II lineages across different species occurrence thresholds. **(C)** Sankey plot summarizing the domain or domain combinations of ECDs in 302 functionally characterized RLKs and their corresponding functional categories. AMS, arbuscular mycorrhizal symbiosis; RNS, root nodule symbiosis; Immu, immunity; Abio, abiotic stress; Deve, development; Repr, reproduction. **(D)** Distribution of functionally characterized domains and their combinations within the RLK I lineage across Viridiplantae taxa. Each black square represents the presence of a specific domain or combination in a given species.

The convergent acquisition of a subset of ECDs across two distinct RLK lineages suggests that these domains may functionally important in signaling perception. To assess the functional spectrum of these shared ECDs, we collected 302 functionally characterized RLKs from previously published studies (Supplemental Table 9). This set encompasses 18 distinct domain types and their associated combinations, a total of 25 functional units (Figure 3C). Among these units, eight types, including LRR, B-lectin, S-locus, PAN, S-domain (combination), C-lectin, LysM and RCC1, are shared between the RLK I and RLK II lineages. The remaining functional units are exclusive to RLK I. Notably, RCC1 is shared by both RLK lineages, its specific fusion with TNFR (forming the RCC1+TNFR combination, that is CRINKLY4 described by (Dievart *et al*., 2020)) was observed exclusively in RLK I.

These 302 RLKs were classified into six functional categories based on their involvement in arbuscular mycorrhizal symbiosis (AMS), root nodule symbiosis (RNS), immunity, abiotic stress response, development, and reproduction. Among them, LRR-RLKs exhibited the broadest functional diversity, encompassing all six functional categories. Malectin, S-domain, WAK, and L-lectin ECDs were also frequently occurred in functionally characterized RLKs, with roles in multiple functional categories except symbiosis. On the other hand, Stress-antifung-RLKs were predominantly involved in biotic/abiotic stress responses and plant development, while LysM-RLKs were exclusively associated with the perception of microbial signals. Functional studies on RLKs with other ECDs remain relatively limited (Figure 3C, Supplemental Table 9).

To better understand the distribution of these 25 functionally characterized ECDs in the RLK I lineage, we mapped their occurrences onto the phylogenetic backbone of green plants (Figure 3D). The result showed that the LRR domain was shown up as an ECD of both chlorophyte and streptophyte RLK I members, supporting its potential as an ancestor ECD type. Moreover, we found that the emergence of domain combinations is closely associated with functional specialization from single domain ECDs. For example, the EGF domain firstly appeared in charophytes, while the GUB-/WAK+EGF domain combination was unique to land plants and the GUB-WAK+WAK+EGF domain combination was appeared much later in seed plants, which is consistent with a previous report (Ngou *et al*., 2024). RLKs with EGF as ECD function in both immunity and development, whereas those RLKs with GUB-/WAK+EGF as ECDs are specialized for immunity. A similar pattern was observed for Malectin+LRR, which Malectin first emerged in charophytes and are specifically involved in plant-microbe interactions after domain fusion with LRR. Notably, the Stress-antifung (DUF26) domain arose in pteridophytes after it separated from bryophytes and showed diverse functions, suggesting a relatively recent domain-swapping or fusion event and function specialization.

### Adaptive expansion and contraction of RLK repertoires across Viridiplantae evolution

It has been reported that the RLK family underwent significant expansion during the divergence of several plant lineages (Gong and Han, 2021; Lehti-Shiu *et al*., 2009; Ngou *et al*., 2024). To further explore RLK family evolution, we analyzed RLKs from the perspectives of both copy number and ECD diversity across 916 green plant species, including 51 chlorophytes, 7 charophytes, 21 bryophytes, 13 pteridophytes, 16 gymnosperms, and 808 angiosperms (Supplemental Table 2). Using RAD, we identified a total of 545285 RLKs across those genomes (Supplemental Figure 7A, Supplemental Table 10, Supplemental Data Set 4). The results revealed that RLK repertoire expansions associated with significant evolutionary transitions of green plant lineages (Figure 4A, Supplemental Table 4). The RLK family experienced two major expansions: one coincides with land plant emergence as reported by (Ngou *et al*., 2024), and the other coincides with seed plant divergence. Beyond the increase in gene copy number, RLKs also exhibited expanded domain repertoires and more diverse ECD domain combinations across green plant lineages (Figure 4B and C, Supplemental Figure 7B and C, Supplemental Table 10). Notably, a significant expansion of ECD diversity coincides with terrestrialization of plant (Supplemental Table 4). These findings suggest that RLK family expansion and ECD diversification are recurrent features across diverse green plant lineages, often coinciding with significant evolutionary transitions.

**Figure 4.**
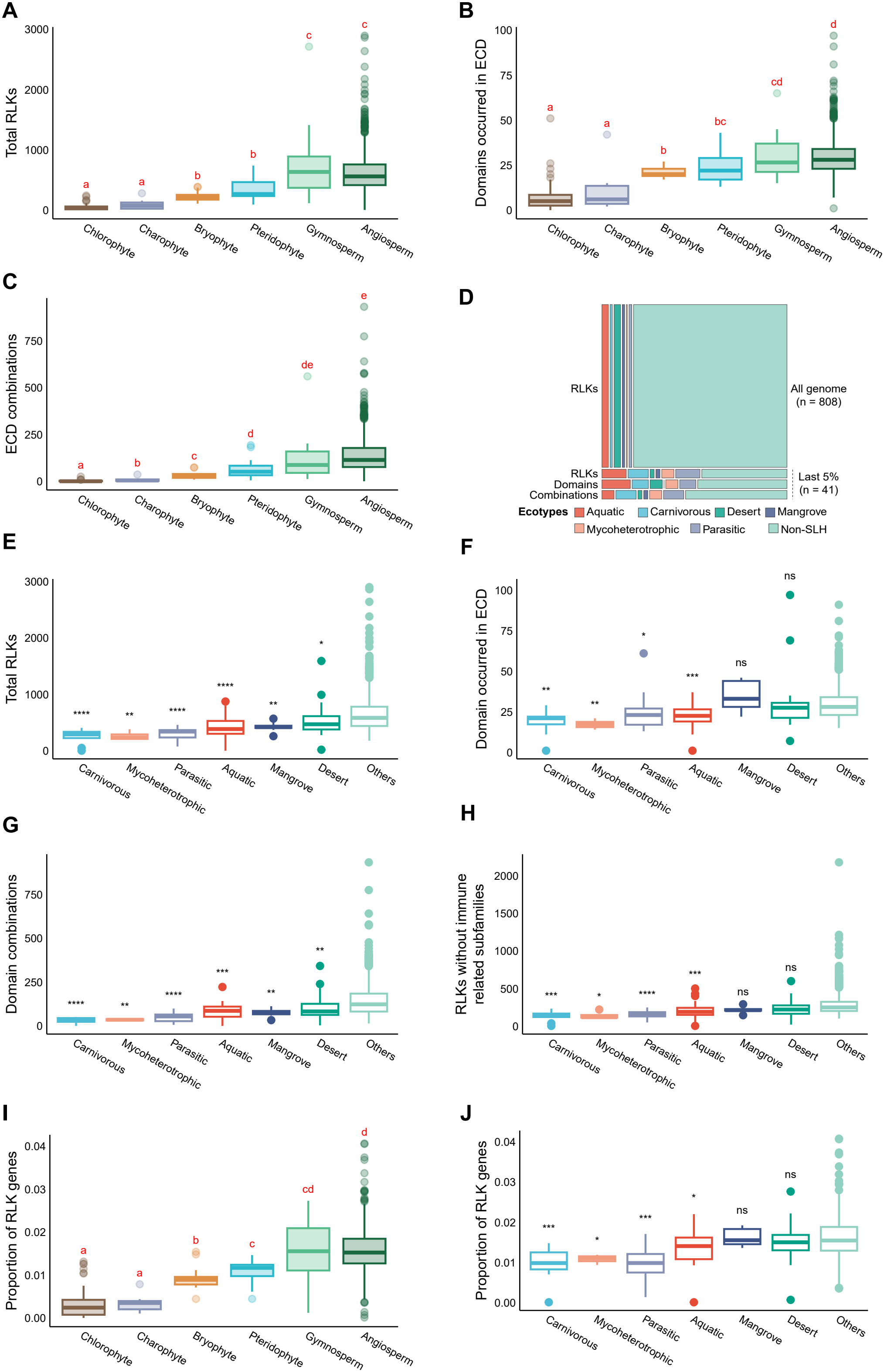
The abundance and ECD diversity of RLKs across Viridiplantae lineages. (A–C) Box plots showing the number of RLKs (A), domains (B), and domain combinations (C) across different taxa across the Viridiplantae. **(D)** Mosaic plot illustrating the proportion of RLKs and ECD diversity in SLH plants compared to non-SLH plants. The vertical length of each square represents the total number of genomes counted (n), while the horizontal length represents the proportion among different SLH or non-SLH groups. **(E–H)** Box plots showing the number of RLKs (E), domains (F), domain combinations (G), and immune-unrelated RLKs (H) between SLH and non-SLH plants. **(I–J)** Box plots showing the proportion of RLK genes across different taxa across the Viridiplantae (I) and between SLH or non-SLH groups (J). All statistical analyses between green plant taxa were performed using pairwise Wilcoxon rank-sum test with FDR correction. Significance levels are indicated by letters on each taxon. All statistical analyses between each type of SLH and non-SLH plants were assessed using Wilcoxon rank-sum test with FDR correction. Statistical significance levels are indicated above each box (* *P*-value < 0.05, ** *P*-value < 0.01, *** *P*-value < 0.001, **** *P*-value < 0.0001). SLH, specialized lifestyles or habitats.

Despite the general trend of multiple rounds of RLK expansion in land plants, exceptions were observed in some recently diverged angiosperms, which possess even fewer RLKs than certain chlorophytes (Supplemental Figure 7A). Given recent studies (Li et al., 2025; Liu *et al*., 2023) documented the reduction of several gene families in SLH plants that typically exhibit fewer interaction with environmental microbes, we investigated whether SLH plants tend to possess a reduced number of RLKs. Among the 808 angiosperms analyzed, 92 SLH plants were identified (including three species assigning to multiple SLHs), accounting for 11.76% of the total, which include carnivorous (10, 1.24%), mycoheterotrophic (4, 0.50%), parasitic (13, 1.60%), aquatic (30, 3.71%), desert (30, 3.71%), and mangrove (11, 1.36%) plants (Figure 4D, Supplemental Table 10). Interestingly, SLH plants are significantly overrepresented in the bottom 5% of genomes (n = 41) ranked by the number of RLKs, domains and domain combinations in ECDs, accounting for 48.78%, 46.34% and 39.02%, respectively. These results suggest that SLH plants exhibit a tendency toward reducing both RLK abundance and ECD diversity.

To further validate these findings, we conducted a direct comparative analysis of the gene number and ECD diversity of RLKs between SLH and non-SLH plants (Figure 4E–G, Supplemental Table 10). The results revealed that the significant reduction of both RLK gene number and ECD diversity occurred in SLH plants, with the exception of desert and mangrove species which did not show a significant decrease in the number of domains (Supplemental Table 4). A recent study reported a significant reduction in the gene number of LRR-RLK XII (Li *et al*., 2025) in aquatic, parasitic, mangrove and carnivorous plants. The members of this subfamily are exclusively involved in pathogen recognition (Ngou *et al*., 2022). To test whether the observed reduction in RLK numbers in these SLH plants is solely contributed by immune-related RLKs, we excluded all RLK subfamilies reported to contain immune-related members including LRR-RLK XII (Ngou *et al*., 2022; Ngou *et al*., 2024), and compared the number of remaining immune-unrelated RLKs between SLH and non-SLH plants (Figure 4H, Supplementary Table S10). The results showed a consistent pattern of RLK reduction across aquatic, carnivorous, mycoheterotrophic, and parasitic plants (Supplemental Table 4). This suggests that the diminished need for signal perception in these species stems from factors beyond merely relaxed selection against environmental pathogens.

To exclude potential confounding effects of genome size or annotation completeness, we normalized RLK counts against the total number of annotated protein-coding genes for each species. This normalized RLK ratio recapitulated the original evolutionary patterns: lineages undergoing major transitions, such as terrestrialization and the origin of seed plants, consistently exhibited elevated RLK ratios (Figure 4I, Supplemental Table 10). Similarly, within SLH plants, the RLK ratio followed the same trend observed for immune-unrelated RLKs (Figure 4J, Supplemental Table 10). Furthermore, to rule out the possibility that the RLK reduction in SLH species was caused by the lineage-specific evolution rather than adaption to SLHs, we compared RLK and immune-unrelated RLK counts, and ECD diversity between SLH species and their non-SLH relatives (Supplemental Table 11). The results indicated that RLK reduction holds true across most lineages, with exceptions limited to orders with insufficient taxonomic sampling, including Nymphaeales, Acorales, and Santalales lacking non-SLH lineages, as well as Ceratophyllales, Zygophyllales, and Oxalidales comprising only one or two species. Together, these results confirmed the validity of RLK expansion and reduction patterns in SLH species after accounting for genomic and phylogenetic confounders.

### The complex origin of ECDs in RLK I lineage by domain swapping of ancestral LRR-RLKs

Previous studies have proposed that LRR may be the ancient ECD of RLKs and domain swap may involve in shaping the RLK ECD diversity of land plants (Gong and Han, 2021; Ngou *et al*., 2024). This notion was supported by our finding that the LRR domain is the most frequent ECD in chlorophyte RLK I lineages, whereas it is completely absent from the RLK I proteins identified in rhodophytes (Supplemental Data Set 4). To further investigate ECD evolution, we constructed a phylogenetic tree using the 75 representative plant species (Supplemental Data Set 5). Based on chlorophyte distributions, this tree resolves into three major clades (I–III). Within the topology, LRR-RLKs are broadly distributed across all clades, whereas RLKs with other ECDs appear as scattered sublineages embedded within LRR-RLK branches (Figure 5A). This supports the hypothesis that the LRR domain was likely the first integrated ECD in the RLK I lineage, originating in the common ancestor of the Viridiplantae.

**Figure 5.**
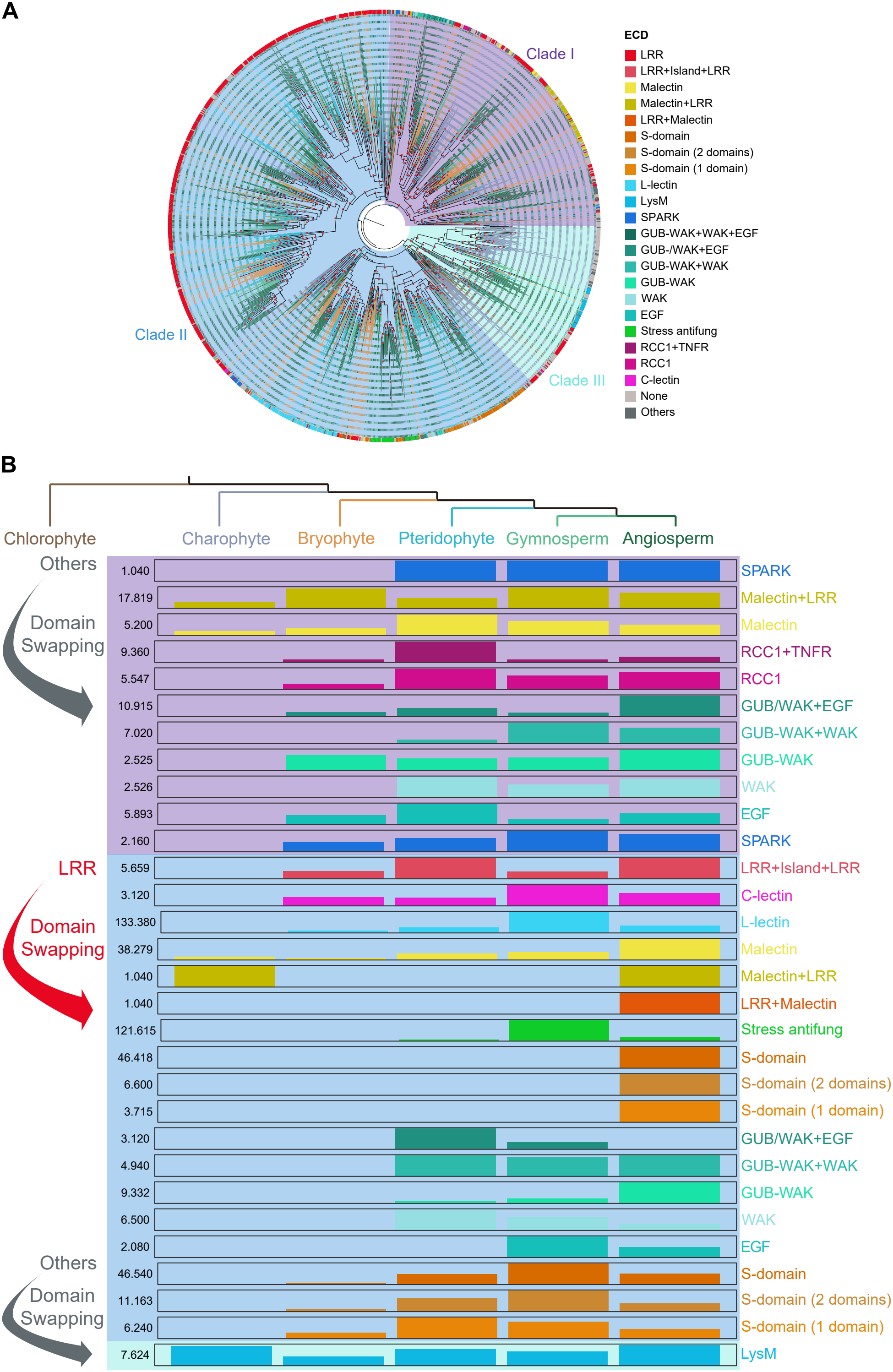
Phylogenetic distribution of functional ECDs within the RLK I phylogeny. **(A)** Phylogenetic tree of kinase domain sequences from RLK I in representative green plants. The tree is divided into three clades (Clade I to III). Functionally characterized ECDs, comprising single domains or domain combinations, are indicated by colored rings, while taxonomic groups are denoted by branch colors. Nodes with SH-aLRT ≥ 80 and UFboot ≥ 90 are marked with red and blue circles, respectively. **(B)** Analysis of the evolutionary origins of diverse ECDs within the RLK I phylogeny. Bar plots depict the number of independent origin events for known functional ECDs across different taxa. Based on species relationships, we infer that distinct ECD architectures may have originated in specific chlorophyte lineages and were subsequently acquired by other clades through domain swapping. The maximum copy number for each ECD group is indicated to the left of the corresponding bar.

The phylogenetic tree also provides a framework for investigating the evolutionary history of RLKs with distinct ECDs. By analyzing the evolutionary trajectories of ECDs in functional RLK members, we identified complex patterns of ECD integration (Figure 5B). The results clearly present the history of ECD integration of functional characterized RLKs. For example, RLKs with CRINKLY4 (RCC1+TNFR and RCC1), LRR+Island+LRR, C-lectin, Stress-antifung, and LysM each formed a single dominant monophyletic lineage, suggesting that these ECDs were each derived from a single ancestral integration event. As for the L-lectin domain, it was already shown up in the form of an L-lectin+DUF642+L-lectin combination in ECDs of charophyte *Penium margaritaceum* RLKs (Figure 3D). However, the major L-lectin subgroup primarily emerged in land plants (Figure 5B), suggesting the major lineage of RLK I containing L-lectin ECD was first originated in embryophytes.

In contrast, functionally characterized RLKs bearing several other ECDs form multiple distinct lineages on the phylogeny, indicating that identical ECDs have been independently integrated into RLKs multiple times. For example, Malectin-containing RLKs are distributed across two distantly related clades within RLK I (Figure 5B), suggesting at least two independent origins of this ECD. Both ancestral fusion events subsequently expanded throughout streptophyte evolution, forming two subfamilies with similar ECDs. Additionally, a few RLKs with Malectin or Malectin+LRR ECDs are scattered across the phylogeny, likely due to ongoing domain-swapping events (Figure 5A). One lineage of S-domain RLKs (Clade II) and another comprising GUB-WAK/WAK/EGF RLKs (Clade I) can be traced to early land plants. In contrast, other lineages bearing the same ECDs arose through later, lineage-specific fusion events: angiosperm-specific for GUB-WAK/WAK/EGF RLKs and vascular plant-specific for S-domain RLKs (Figure 5B). The Stress-antifung-RLKs, LysM-RLKs and SPARK-RLKs also experienced independent fusions at multiple evolutionary time points, further highlighting the dynamic nature of ECD swapping (Figure 5B). Additionally, Thaumatin-RLKs are sporadically dispersed throughout the phylogenetic tree, and species-specific fusion of SPARK to RLK was detected in charophyte *Klebsormidium nitens*, probably suggesting rapid and frequent domain swapping during species speciation.

## DISCUSSION

In this study, we performed a comprehensive evolutionary analysis of RLK genes across green plants by surveying 916 green plant genomes using RAD. We observed not only the parallel expansion of RLK abundance and diversity coincided with the evolution of complex lifestyles, morphological diversification, and terrestrial adaption environments of plants, but also an adaptive reduction in RLK repertoire among SLH angiosperms that interact less with environmental microbes, reflecting the dynamic and convergent nature of RLK evolution to changing ecological or environmental selections. These results provide insights into the evolutionary trajectory of the RLK gene family in green plants.

Recent studies have traced RLKs with canonical ECD-TMD-KD architecture to chlorophytes (Ngou *et al*., 2026; Ngou *et al*., 2024), yet the RLK abundance, ECD diversity, and their variation across a broad range of chlorophyte species have not been comprehensively examined. Through a broader sampling of chlorophyte genomes, we discovered that RLK genes are abundantly distributed across all investigated chlorophyte genomes (Figure 2A). These results not only confirm the presence of LRR-RLKs in chlorophytes but also show a previously unrevealed abundance of RLKs with diverse ECDs in them. Furthermore, a substantial proportion of chlorophyte RLKs exhibit extracellular regions greater or equal to seven amino acids, designated RLK-UEs (Supplemental Figure 2), implying the potential existence of unannotated ECDs and an underestimation of RLK ECD repertoires in this lineage. This is validated by our structure prediction and clustering results that most chlorophyte RLK-UEs adopt folds similar to known streptophyte RLK ECDs despite low sequence identity (Fident < 0.3), suggesting structure convergence of sequence-irrelevant ECD structures. Additionally, all 127 *C. reinhardtii* RLKs show transcriptional activity according to the ALGAEpath 2.0 database (Supplemental Table 12), and the mutant of 10 RLK-UEs from *C. reinhardtii* display altered responding to light, CO_2_, and temperature stimuli (Supplemental Table 13) (Fauser et al., 2022). These features further revealed the potential functional importance of chlorophyte RLKs and RLK-UEs, though experimental validation remains essential to confirm their specific biological functions.

Our phylogenetic analysis reveals that green plant RLKs originated from independent kinase lineages that diverged prior to the plant and animal split (Figure 6A). Specifically, streptophytes and chlorophytes independently expanded one of those lineages as their dominant repertoire, with RLK I prevailing in streptophytes and RLK II in chlorophytes. Notably, the ECD-TM-KD architecture of RLK I can be traced back at least to the common ancestor of Archaeplastida, although LRRs serving as the ECD were observed only in the green lineage. In contrast to the deep divergence of their intracellular KDs, RLK I and RLK II share over 70 different domains in their ECDs, many of which are functionally characterized. This indicates that despite their distinct intracellular origins, these lineages convergently recruited similar ECD “building blocks” to sense extracellular ligands (Bañales et al., 2026; Chen et al., 2023; Ngou et al., 2025). This evolutionary pattern reveals that while the divergence in KDs drove distinct intracellular signaling pathways, the convergent recruitment of ECDs reflects a shared necessity for binding similar ligands and executing similar sensing functions.

**Figure 6.**
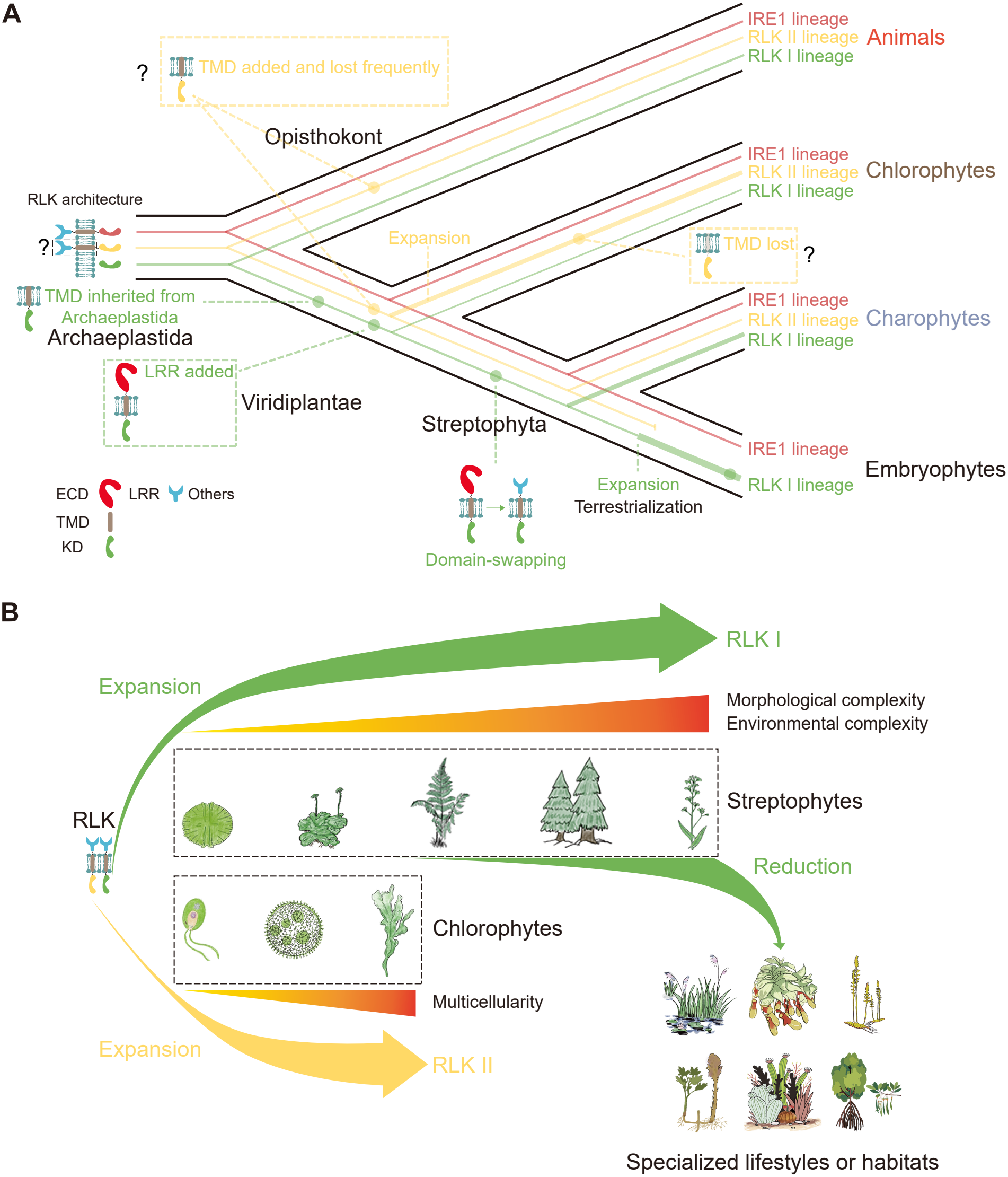
Schematic diagrams illustrating the evolutionary trajectories of different RLK lineages and their adaptive evolution in green plants. **(A)** Evolutionary trajectories of the three different RLK clades (RLK I, II, and IRE1 within RLK III). Three distinct kinases were acquired by the common ancestor of Opisthokonts and Viridiplantae. Following the divergence of green plants, the RLK I kinase lineage acquired a TMD and a LRR prior to the split of chlorophytes (more likely from the ancestor of the Archaeplastida). In contrast, the RLK II clade was entirely lost after the terrestrialization of plants in the embryophytes. ECD, extracellular domain; TMD, transmembrane domain; KD, kinase domain; LRR, leucine-rich repeat. **(B)** The RLK I and RLK II lineages underwent parallel expansion, with RLK I expanded alongside the increased morphological and living environmental complexity of streptophytes, and RLK II evolution in relation to multicellularity in chlorophytes. However, the RLK I repertoire also experienced a reduction in species with specialized lifestyles or habitats.

Considering the well-established role of RLKs in perceiving self-derived and external signals, their evolutionary pattern appears tightly coupled with the increasing complexity of plant life (Figure 6B). In chlorophytes, the significant expansion of RLKs in colonial and multicellular lineages likely reflects the increased demand for cell-to-cell communication. This trend is profoundly amplified in streptophytes, where the colonization of land and the subsequent evolution of specialized morphologies necessitated the perception of novel environmental and endogenous cues. For instance, RLKs are critical in recognizing pathogen-associated molecular patterns (PAMPs) to activate immunity (Lee et al., 2021; Monaghan and Zipfel, 2012), sensing chitosan oligosaccharides (COs) or lipo-chitooligosaccharides (LCOs) to activate symbiotic pathways (Chiu and Paszkowski, 2020; Limpens *et al*., 2015), and interacting with peptides to regulate plant growth (Manhaes et al., 2021; Vaid et al., 2013) and reproduction (Cui et al., 2022; Zhong and Qu, 2019). Many of these signaling requirements emerged following plant terrestrialization, coinciding with the significant expansion of RLK gene numbers and ECD repertoires in land plants. This pattern is also consistent with the expansion of the nucleotide-binding site-leucine rich repeat receptor (NLR) family, which functions as intracellular receptors for pathogen recognition and also expanded in response to increased pathogen burden during terrestrial colonization (Feng et al., 2024). Furthermore, seed plants experienced an additional wave of RLK expansion and ECD diversification, likely reflecting the fine-tuned regulation of reproductive organs (Cui *et al*., 2022), seed-tissue signal exchange (Luo et al., 2005), and enhanced environmental adaptability and diversity resulting from the emergence of seed organs (Igea et al., 2017).

The adaptive evolution of RLK repertoires is also characterized by reductions in response to SLHs (Figure 4B). SLH plants often undergo organ modification, vestigialization or loss (Ankure et al., 2023; Davis et al., 2007; Edwards and Donoghue, 2006; Li et al., 2022; Ware et al., 2023), experience reduced microbe interactions (Delaux and Schornack, 2021; Wang et al., 2017; Wang et al., 2012), and encounter attenuated environment stimuli (Li *et al*., 2022; Yu et al., 2023). Our previous study demonstrated that the reduction of NLRs and immune-related RLKs in these SLH plants likely driven by reduced pathogen burden (Li *et al*., 2025). By extending this observation to non-immune RLKs, our current findings reveal that the overall reduction in the RLK repertoire cannot be solely attributed to relaxed external pathogen burden. Instead, the reduction is intrinsically linked to morphological simplification. The loss of specific organs and the rearranging of internal developmental networks collectively diminish the demand for both environment and self-perception.

Over the past 35 years, functional studies in land plants have demonstrated that RLKs with diverse ECDs play critical roles in perceiving various self-derived and external signals (Cui *et al*., 2022; Liang and Zhou, 2018; Ngou *et al*., 2026; Zhu et al., 2024). Combining the phylogenetic result (Figure 6B) of RLK I kinases, we found that the LRR domain may have been the first integrated ECD following the emergence of the canonical ECD-TMD-KD structure in the RLK I lineage. Frequent gains and losses of LRR domains have been observed throughout the evolution of LRR-RLK subfamilies (Man et al., 2020; Man et al., 2023), implying the diversity of ECDs of the RLK family may have arisen through domain-swapping building upon this foundation. The RLK I lineage has been divided into subgroups based on phylogenetic relationships and their ECDs (Shiu and Bleecker, 2001b; Shiu *et al*., 2004). Our phylogenetic analysis reveals that RLK I members with the same or closely related ECDs may originate from multiple evolutionary events among different land plants taxa, which have not been reported systematically. For instance, Malectin and WAK domains were independently integrated into the RLK I lineage multiple times via domain swapping probably at distinct evolutionary stages, with each resulting clade containing functionally characterized members. These findings challenge the prevailing view that RLKs sharing identical ECDs (except LRR) belong to single subfamilies. Instead, they reveal a more complex functional diversification pattern.

In summary, this study identified RLK genes from 916 green plant genomes using the newly developed RAD pipeline. Phylogenetic analysis revealed that both chlorophytes and streptophytes inherited three different ancestral RLK lineages. The current RLK repertoires in chlorophytes and streptophytes are dominated by the RLK II and RLK I members, respectively, due to the independent amplification of the two lineages. The expansion and contraction of RLK repertoires and the diversification of ECD complexity are closely associated with variations in signal perception requirements during plant morphological evolution and ecological adaption. Comparative analysis of ECD profiles in streptophytes and chlorophytes revealed repeated convergent recruitment of a common suite of ECD types in these two anciently separated lineages. Evolutionary trajectory analysis suggests that the LRR domain represents the most ancient integrated ECD in the RLK I lineage, with frequent domain-swapping events contributing to the extensive ECD diversity observed throughout the streptophyte RLK evolution. These findings provide substantial evidence of the ancient origin, diversification and adaptive evolution of the RLK family receptors in plants.

## Materials and Methods

### The genome data collection

All 916 genomes and their annotated protein sequence files used in this study were collected from the public article and were downloaded from the public data source (Supplementary Table S2). The dataset comprised 51 chlorophytes, seven charophytes, 21 bryophytes, 13 pteridophytes (six lycophytes and seven ferns), 16 gymnosperms, and 808 angiosperms. Outgroup species for ePK superfamily phylogenetic analysis included five animals, one glaucophyte, 16 rhodophytes, and one prasinodermophyte, all obtained from public databases (see Supplemental Table 2). Representative species were selected from these groups to facilitate phylogenetic tree construction.

### The pipeline implemented by RAD

To reduce the computational burden of whole-proteome annotation, we first screened 939 species proteomes using hmmsearch with the PKinase profile (PF00069) and a relaxed E-value cutoff of 1e-1. This yielded 1307936 candidate proteins with potential KD for downstream analysis.These candidates were analyzed using the RAD algorithm, which integrates HMMER3 (v3.3.2, http://hmmer.org/) and TMBed (Bernhofer and Rost, 2022). Briefly, proteins were scanned via hmmscan against Pfam-A v35 (E-value cutoff: 1e-3) and analyzed by TMBed for TMD prediction. Overlapping domains were excluded to define the final architecture, while TMDs were unconditionally retained. KD were validated using E-value (cutoff: 1e-10, including Pkinase, PK_Tyr_Ser-Thr, Pkinase_fungal, and Pkinase_C), with unqualified hits labeled as Fake_kinase. Proteins containing both a validated TMD and KD were identified as RLKs.

This pipeline identified 546599 RLKs and 690954 ePKs from 939 genomes. Among them, 545285 green plant RLKs were classified into 462030 canonical RLKs (ECD– TMD–KD), 65884 RLK-UE (extracellular region >= 7aa–TMD–KD), and 17371 RLCK-TM (extracellular region < 7aa–TMD–KD). Finally, annotated ECD domains were clustered and renamed by protein clan (Supplemental Table S15).

### Subcellular localization assay of AtRLKs

Subcellular localization assays were performed using transient transformation in tobacco leaves. In brief, full-length DNA (for intron-less genes) or cDNA of each *AtRLK*, amplified from Arabidopsis Col-0 genomic DNA or cDNA (excluding stop codons), was cloned into pCHF1-GFP vector between multiple cloning sites *SacI* and *KpnI* to obtain GFP-tagged AtRLK fusion proteins under the control of the cauliflower mosaic virus 35S (CaMV35S) promoter. The PM marker *CD3-1003* and the ER marker *CD3-959* (Nelson et al., 2007) were used. Constructs were transferred into the *A. tumefaciens* strain GV3101 for tobacco infiltration. For those three *AtIRE1* copies, constructs and the ER marker were transferred into the *A. tumefaciens* strain GV3101 for co-expressing. After incubation at 25°C for 2 days under a 16h/8h light/dark photoperiod, fluorescence signals were observed in leaf cells using confocal microscopy (Andor BC43) at 2–4 days after infiltration. Data were analyzed using Imaris software (https://imaris.oxinst.com/). Experiments were done in triplicate with consistent results.

### Phylogenetic analysis of kinase domains from representative green plants and animal/outgroup species

For phylogenetic analysis of kinase domains from 75 representative green plant (Supplementary Table S2), kinase sequences whose less than 180 amino acids or greater than 360 amino acids were filtered. Filtered high-quality kinase sequences from chlorophytes and streptophytes were clustered using mmseqs2 (v17-b804f) (Steinegger and Söding, 2017) with parameters ’--min-seq-id 0.5 --cov-mode 0 -c 0.6 --cluster-mode 1’, respectively. Representative sequences from each cluster were aligned together with representative animal kinase sequences (Chen *et al*., 2017; Shiu and Bleecker, 2003) obtained from the KinBase (http://kinase.com/web/current/). Multiple sequence alignment was performed using mafft (v7.490) (Katoh and Standley, 2013) with the parameter ’--auto’, trimmed by trimAl (v1.4.rev22, https://vicfero.github.io/trimal/) using parameter ’-gt 0.3’, and sequences containing more than 50% gaps were discarded iteratively. Maximum likelihood (ML) trees were constructed using IQ-TREE2 (v2.0.7) (Minh et al., 2020) and aesthetically enhanced using TreeViewer (v2.2.0) (Bianchini and Sánchez-Baracaldo, 2024) to highlight taxonomic information, and major clades.

For phylogenetic analysis of kinase domains from ePK superfamily, we also filtered through the same standard and searched representative sequences via cd-hit (v4.8.1, http://cd-hit.org) with parameters ’-c 0.4 -n 2 -M 0 -d 0’. MSAs, phylogeny and visualization were the same.

For phylogenetic analysis of RLK I lineage, kinase sequences from representative plants were extracted and filtered with the same standard and analyzed using the same pipeline with modified clustering parameters: ’--min-seq-id 0.6 --cov-mode 0 -c 0.7 --cluster-mode 1’ for downstream analysis.

### Distant RLK candidates’ detection via jackHMMER

For better researching the PF00069 HMM model in detecting chlorophyte kinases, we searched all distant kinases via jackhmmer using parameters ’--incE 1e-5 --incdomE 1e-5 -E 1e-10 --domE 1e-10 -N 5’. The FN rate was defined as the number of RLKs newly identified by jackhmmer divided by the total number of RLKs identified by jackhmmer.

### Mapping 916 green plant RLKs to different RLK lineages

Based on the results of phylogenetic analysis of RLKs from representative green plant species, we obtained representative kinase sequences of each RLK lineage. Kinase sequences of all RLKs from 916 genomes were extracted and used as queries for BLASTp searches against the representative lineage kinases using diamond (v2.0.14.152) (Buchfink et al., 2015), with the parameters ’blastp --top 1 --query-cover 40 --fast’ and an E-value cutoff of 1E-10. All RLKs were assigned to different RLK lineages according to that of their best BLASTp hits. Kinases that matched to multiple lineages with very close E-values and scores were classified as ’unknown’, while those with no hits were classified as ’unmapped’.

### Structural prediction and analysis of extracellular regions among chlorophyte RLK-UEs

Three-dimensional structures of chlorophyte RLK-UE extracellular regions were generated using ColabFold (Kim *et al*., 2025) via a local installation of localcolabfold (v1.5.5, https://github.com/YoshitakaMo/localcolabfold/). Multiple sequence alignments (MSAs) were constructed using the remote ColabFold server. These MSAs were subsequently folded locally using pretrained AlphaFold2 models. Predictions employed the parameters ’--amber --use-gpu-relax --num-recycle 3’. Models were filtered to retain 718 high-confidence structures based on thresholds of pLDDT > 70 and pTM > 0.5. The remaining high-confidence structures were clustered using FoldSeek (v10.941cd33) (van Kempen et al., 2024) based on pairwise TM-scores with parameter ’--cov-mode 1’.

To assess structural similarity with land plants, predicted high-confidence chlorophyte extracellular structures were compared against *A. thaliana* (UP000006548_3702_ARATH_v6) and *Z. mays* (UP000007305_4577_MAIZE_v6) entries from the AFDB (https://alphafold.com/download). Structural alignments were performed using FoldSeek with parameter ’--exhaustive-search 1 --cov-mode 2 -c 0.6 --input-format 1’. Alignments were retained only if they exhibited query coverage >80% and non-zero alignment probability. Sequence similarity within these structurally aligned regions was quantified using the FoldSeek identity (Fident) score, defined as the proportion of identical amino acids among all aligned residue pairs. Representative structures from distinct RLK-UE clusters were mapped to their closest angiosperm counterparts in the AFDB and were visualized using the easy-msa module of FoldMason (v4.dd3c235) (Gilchrist et al., 2026). Detailed alignment data are provided in Supplemental Data Set 1, and representative structural visualizations are presented in Supplemental Figure 3D.

### Statistical analysis

Proportions of RLK genes were calculated as the ratio of RLK counts to the total protein count in each species’ filtered proteome. The total RLKs, domains and domain combinations in ECDs, and proportions of RLK genes were compared between groups employing the Wilcoxon rank-sum test with FDR correction (R package rstatix, v0.7.2).

## Data Accessibility

All analyzing data and results in the context could be found in Supplementary Materials. The RAD pipeline was uploaded to the website https://github.com/jdasfd/RAD for usage. All protein files of Angiosperms could be accessed on the website https://efg.nju.edu.cn/AirDB. Source data are provided with this paper.

## Acknowledgements

This work was supported by the National Natural Science Foundation of China (32270241 to Zhu-Qing Shao), the NSFC-FDCT Grant (32461160254 to Jian-Qun Chen), and the Nanjing University PhD Student Zhujian Program (ZJJH2026A09 to Sai-Xi Li). Sai-Xi Li is supported by Doctoral Student Program of the Young S&T Talents Cultivation Project, CAST. We thank Ms. Wei-Li Wu for providing the cartoon elements in Figure 1 and 6. We are grateful to the High Performance Computing Center (HPCC) of Nanjing University for doing the numerical calculations in this paper on its blade cluster system.

